# Mitochondrial ClpXP restrains vascular smooth muscle cell senescence and pharmacological ClpP activation attenuates aortic senescence and atherosclerosis

**DOI:** 10.64898/2026.12.18.775296

**Authors:** Felipe Paredes, Katherine Bazan-Llabres, Francisca Munoz, Gloria Salazar, Alejandra San Martin

## Abstract

Vascular smooth muscle cell (VSMC) senescence contributes to atherosclerosis, yet the role of mitochondrial proteostasis in this process remains incompletely understood. We previously linked mitochondrial ClpXP function to NAD⁺ metabolism and SIRT1 activity in VSMCs. Here, we investigated whether ClpXP restrains VSMC senescence and whether pharmacological activation of ClpP attenuates atherosclerosis. Replicative senescence in human aortic smooth muscle cells (HASMCs) was associated with decreased CLPX abundance, increased ClpP abundance, and accumulation of the ClpXP substrate UQCRC2, consistent with impaired ClpXP-dependent proteolysis. Depletion of either ClpP or CLPX increased p16^INK4A^, p21^CIP1^, and p53 abundance and the percentage of senescence-associated β-galactosidase (SA-β-gal)-positive cells, while decreasing Lamin B1 and SIRT1 abundance. Conversely, CLPX overexpression attenuated angiotensin II (AngII)-induced increases in senescence-associated markers. The ClpP activator TIC10 reduced SA-β-gal positivity induced by AngII or CLPX depletion, but not that observed following ClpP depletion, and attenuated the cholesterol-induced increase in p16^INK4A^ abundance. SIRT1 depletion diminished the effects of TIC10 on senescence-associated protein abundance, implicating SIRT1 in this response. In high-fat diet-fed ApoE-deficient mice, TIC10 reduced aortic SA-β-gal activity and atherosclerotic lesion burden in both the aortic arch and descending aorta. Together, these findings identify mitochondrial ClpXP as a regulator of VSMC senescence-associated phenotypes and support pharmacological activation of ClpP as a potential strategy to attenuate vascular senescence and atherosclerosis.

## 1. Introduction

In healthy arteries, differentiated vascular smooth muscle cells (VSMCs) regulate vascular tone and maintain the structural integrity of the vessel wall. Despite their specialized contractile function, VSMCs retain remarkable phenotypic plasticity, enabling them to undergo phenotypic modulation in response to pathological stimuli. Lineage-tracing and single-cell transcriptomic studies have revealed extensive heterogeneity among VSMC-derived cell populations within atherosclerotic lesions, including fibrous cap cells, macrophage-like cells, foam cells, and osteochondrogenic cells (1, 2).

Cellular senescence represents one of the potential outcomes of VSMC phenotypic modulation under pathological conditions (3). Senescence is characterized by persistent cell-cycle arrest and is commonly associated with increased abundance of cell-cycle regulators such as p16^INK4A^, p21^CIP1^, and p53, remodeling of the nuclear lamina accompanied by loss of Lamin B1 (4, 5), increased senescence-associated β-galactosidase (SA-β-gal) activity, and the development of a pro-inflammatory senescence-associated secretory phenotype (SASP) (6–10). VSMC senescence can arise from repeated cell division or in response to cellular stressors, including oxidative stress, DNA damage, and inflammatory stimuli (11, 12). Once established, senescence may perpetuate the dedifferentiated VSMC phenotype by limiting the capacity of these cells to regain their contractile identity (13). Although VSMC senescence has been implicated in atherosclerotic plaque progression and vulnerability, the mechanisms governing its development remain incompletely understood.

Mitochondrial dysfunction, impaired proteostasis, and alterations in NAD⁺ metabolism are prominent features of aging and cellular senescence. Reduced NAD⁺ availability can compromise the activity of NAD⁺-dependent sirtuins (14, 15), particularly SIRT1, which plays an important role in metabolic regulation and cellular stress resistance (16). In the vasculature, SIRT1 has been implicated in protection against DNA damage, cellular senescence, and atherosclerosis (17–19). Moreover, mitochondrial dysfunction can promote cellular senescence through alterations in the NAD⁺/NADH ratio and activation of AMPK-dependent signaling pathways (20, 21). Despite the recognized association between declining proteostasis and cellular senescence (22), whether mitochondrial protein quality control regulates the metabolic pathways that restrain VSMC senescence remains largely unexplored.

The mitochondrial ClpXP protease consists of the proteolytic subunit ClpP and the ATP-dependent unfoldase CLPX, which recognizes, unfolds, and translocates protein substrates into the proteolytic chamber of ClpP (23–25). TIC10 (TRAIL-inducing compound 10; also known as ONC201 or dordaviprone) is a small molecule of the imipridone class originally identified for its ability to induce TNF-related apoptosis-inducing ligand (TRAIL) expression in cancer cells (26). TIC10 was subsequently shown to bind directly to ClpP and stimulate its proteolytic activity independently of CLPX (27). Although the biological consequences of ClpP activation are context dependent (28), its role in regulating VSMC senescence has not been established.

Our previous work identified the mitochondrial protein Poldip2 as a regulator of VSMC differentiation and demonstrated that its interaction with CLPX regulates ClpXP-dependent substrate turnover (29, 30). We subsequently showed that enhancing ClpXP function or directly activating ClpP pharmacologically promotes a differentiated, anti-inflammatory VSMC phenotype by increasing the NAD⁺/NADH ratio and SIRT1 activity (31). Furthermore, pharmacological activation of ClpP with TIC10 attenuated experimental abdominal aortic aneurysm formation (31). These findings established a functional link between mitochondrial proteolysis, cellular redox metabolism, and VSMC phenotypic regulation.

Given the contribution of VSMC senescence to vascular aging and atherosclerosis (7, 10, 32), we hypothesized that ClpXP-dependent mitochondrial proteolysis restrains VSMC senescence. Here, we show that loss of ClpXP function promotes cellular senescence, whereas genetic enhancement of ClpXP function or pharmacological activation of ClpP protects VSMCs against stress-induced senescence. We further identify SIRT1 as a mediator of the protective effects of ClpP activation and demonstrate that TIC10 attenuates vascular senescence and atherosclerotic lesion formation in ApoE-deficient mice. Together, our findings identify mitochondrial proteostasis as a regulator of VSMC senescence and highlight ClpP as a potential therapeutic target in atherosclerosis.

## 2. Materials and methods

### 2.1. Cell culture and replicative senescence

Primary human aortic smooth muscle cells (HASMCs; Gibco, Thermo Fisher Scientific, catalog no. C0075C) were cultured in Medium 231 (catalog no. M231500) supplemented with Smooth Muscle Growth Supplement (SMGS; catalog no. S00725) according to the manufacturer’s instructions.

Replicative senescence was studied by comparing cells at passage 4 (P4) and passage 11 (P11) and, in a passage series, from P5 to P11. Whole-cell lysates were prepared from cells harvested at the indicated passages.

### 2.2. Gene silencing and overexpression

ClpP, CLPX and SIRT1 were silenced using gene-specific small interfering RNAs (siRNAs) as previously described(31). The siRNA sequences (5′–3′) were: siCLPX, CAGAUUGGCACUAGAACGA[dT][dT]; siClpP, GCUCAAGAAGCAGCUCUAU[dT][dT]; and siSIRT1, GUGUCAUGGUUCCUUUGCA[dT][dT]. Cells were transfected using Lipofectamine RNAiMAX (Thermo Fisher Scientific), with AllStars Negative Control siRNA (Qiagen, catalog no. 1027281) as the non-targeting control (siC) at 40nM. CLPX was overexpressed with an adenoviral vector (Ad_ClpX; Vigene Biosciences, VH847033), with an empty vector (Ad_C; Vigene Biosciences, CV10001) as control.

### 2.3. Induction of senescence and treatments

HASMCs in serum free media, were exposed to angiotensin II (AngII, 100 nM) or to water-soluble cholesterol complexed with methyl-β-cyclodextrin (10 µg/mL; Sigma-Aldrich, catalog no. C4951) for 72 h. TIC10 (1 µM; Cayman Chemical) was applied for 48 h. AngII was added after initiation of Ad_ClpX or TIC10 treatment.

### 2.4. Immunoblotting

Proteins were separated by SDS-PAGE and transferred onto Immobilon-P polyvinylidene difluoride (PVDF) membranes (0.45 µm; MilliporeSigma, catalog no. IPVH00010). Membranes were probed for p16INK4A, p21CIP1, p53, Lamin B1, ClpP, CLPX, UQCRC2 and SIRT1 (Table 1). β-actin (ACTB) or β-tubulin (TUBB) served as loading controls. Bands were quantified by densitometry using a scanner and normalized to the loading control.

**Table 1.** Antibodies used in this study.

| **Protein** | **Company** | **Catalog number** |
|---|---|---|
| p16INK4A | Proteintech | 10883-1-AP |
| p21CIP1 | Cell Signaling | 2947S |
| p53 | Cell Signaling | 2524 |
| p53 | Santa Cruz | sc-99 |
| Lamin B1 | Santa Cruz | sc-20682 |
| ClpP | Cell Signaling | 14181S |
| CLPX | Abcam | ab168338 |
| CLPX | GeneTex | GTX53477 |
| UQCRC2 | GeneTex | GTX114873 |
| SIRT1 | Cell Signaling | 8469S |
| SIRT1 | Cell Signaling | 9475S |
| ACTB | Sigma-Aldrich | A5441 |
| TUBB | Cell Signaling | 2128S |
| TUBB | Proteintech | 80713-1-RR |

### 2.5. Senescence-associated β-galactosidase

SA-β-gal activity was detected using a histochemical staining kit (Sigma, CS0030) with X-gal as substrate. Cells exhibiting blue-green cytoplasmic staining were scored as SA-β-gal-positive. For each experimental condition, four microscopic fields were analyzed, with at least 100 cells counted per field. The percentage of SA-β-gal-positive cells was calculated relative to the total number of cells counted. Data were obtained from at least four independent biological experiments.

### 2.6. Animals

Male apolipoprotein E-deficient (ApoE−/−) mice (C57BL/6 background, 10 week old; Jackson Laboratory) were fed a previously characterized high-fat diet (33) obtained from *Research Diets* for 5 weeks and received TIC10 (25 mg/kg) or vehicle by oral gavage twice weekly.

Atherosclerotic lesion area in the aortic arch and descending aorta was quantified en face and expressed as a percentage of the respective surface area. Aortic SA-β-gal activity was assessed histochemically and by a fluorogenic assay using fluorescein di-β-D-galactopyranoside (FDG); fluorescence was normalized to tissue weight. In a separate short-term experiment, mice received TIC10 at 50 mg/kg over 7 days (IP two doses spaced 3 days apart), and hearts were collected for immunoblotting. Animal procedures were approved under protocols PROTO201900033 (Florida State University) and PROTO201800048 (Emory University).

### 2.7. Statistics

Data are presented as box-and-whisker plots, with whiskers extending from the 5th to the 95th percentile, or as individual observations with summary lines; the cholesterol experiment is shown as bars with individual observations and error bars. The biological experimental unit and independent sample size and statistical test for each comparison will be specified in the figure legends. For variables that passed the Shapiro-Wilk normality test, significance was determined using a t-test for unpaired samples, 1-way ANOVA, or 2-way ANOVA, followed by Dunnett’s or Tukey’s post-hoc test for multiple comparisons. Non-parametric variables and ranks were compared using the Mann-Whitney test or the Kruskal-Walli’s test. The GraphPad Prism 11 software was used for statistical analysis. A threshold of P<0.05 was considered significant.

## 3. Results

### 3.1. Impaired ClpXP function associates and promotes vascular smooth muscle cell senescence

We first examined whether replicative senescence is associated with changes in the abundance of ClpXP components in human aortic smooth muscle cells (HASMCs). Compared with early-passage HASMCs (P4), late-passage cells (P11) exhibited increased protein abundance of the senescence markers p16^INK4A^, p^21CIP1^ and p53 (Figures 1A–D). Notably, the canonical ClpXP substrate UQCRC2 accumulated in late-passage HASMCs (Figures 1 A,E), suggesting impaired ClpXP-dependent proteolysis. Analysis of the individual components of the complex revealed a decrease in CLPX protein abundance accompanied by an increase in ClpP protein abundance in P11 cells (Figures 1A,F,G). Together, these findings suggest that, despite the increased abundance of its proteolytic subunit, the proteolytic function of the ClpXP complex is compromised during replicative senescence.

**Figure 1.**
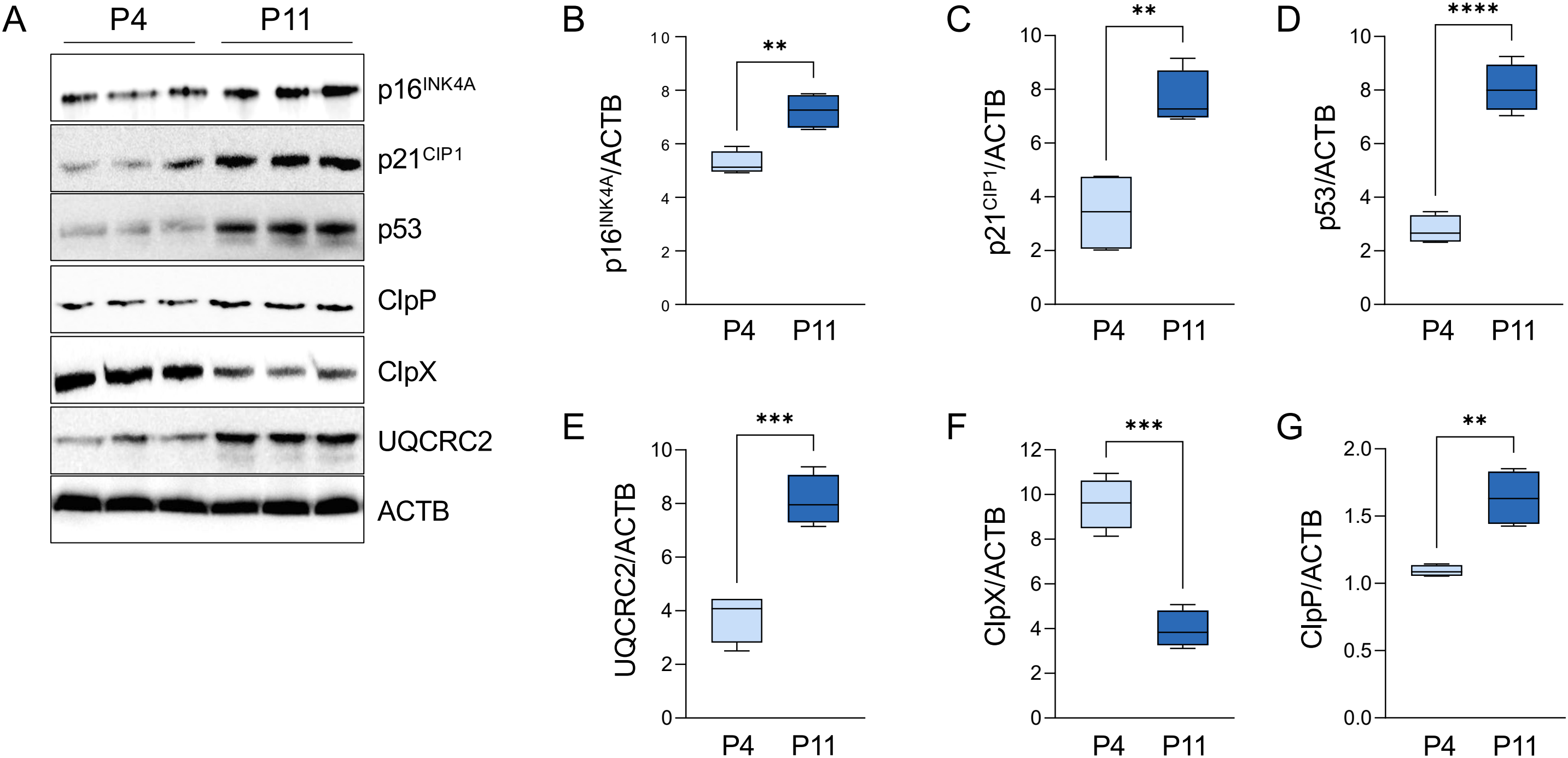
Altered ClpXP protein abundance and UQCRC2 accumulation during replicative senescence in HASMCs. (A) Representative immunoblots of p16^INK4A^, p21^CIP1^, p53, ClpP, CLPX (labeled ClpX), UQCRC2, and β-actin (ACTB) in early-passage (P4) and late-passage (P11) human aortic smooth muscle cells (HASMCs). (B–G) Densitometric quantification of p16^INK4A^ (B), p21^CIP1^ (C), p53 (D), UQCRC2 (E), CLPX (F), and ClpP (G), normalized to ACTB. Box-and-whisker plots show the median and interquartile range, with whiskers extending from the 5th to the 95th percentile. **P < 0.01, ***P < 0.001, and ****P < 0.0001.

To determine whether impaired ClpXP function is sufficient to promote cellular senescence, we individually silenced ClpP and CLPX in HASMCs. First, we confirm that depletion of either component resulted in impaired ClpXP-dependent proteolysis as evident by the accumulation of UQCRC2 (Figures 2A,B). Both interventions significantly increased the protein abundance of p16^INK4A^, p21^CIP1^ and p53 (Figures 2A,C–E), while decreasing Lamin B1 abundance (Figures 2A,F). Furthermore, consistent with our previous findings (31), depletion of either ClpP or CLPX decreased SIRT1 protein abundance (Figures 2A,G). These molecular changes were accompanied by a marked increase in the percentage of SA-β-gal-positive cells (Figures 2H,I).

**Figure 2.**
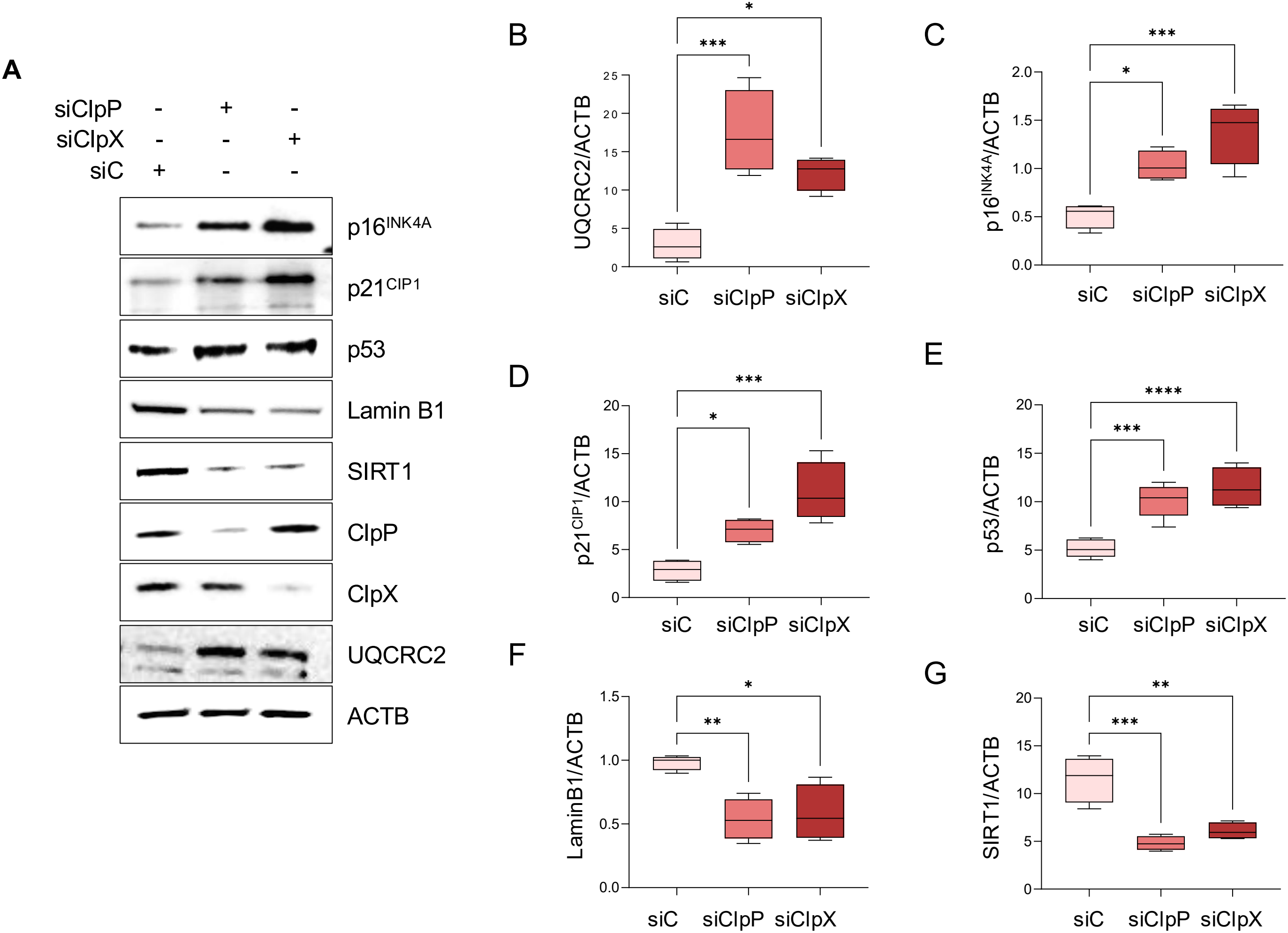
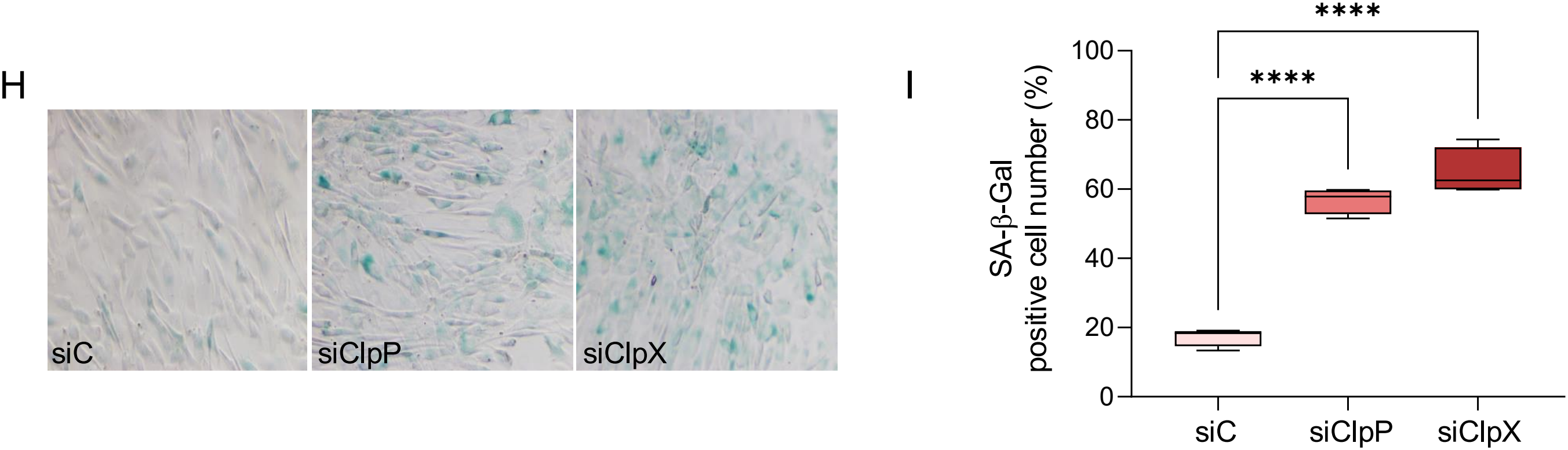
Depletion of ClpP or CLPX promotes senescence-associated changes in HASMCs. HASMCs were transfected with a non-targeting control siRNA (siC) or siRNAs targeting ClpP (siClpP) or CLPX (siClpX). (A) Representative immunoblots of p16^INK4A^, p21^CIP1^, p53, Lamin B1, SIRT1, ClpP, CLPX, UQCRC2, and ACTB. (B–G) Densitometric quantification of UQCRC2 (B), p16^INK4A^ (C), p21^CIP1^ (D), p53 (E), Lamin B1 (F), and SIRT1 (G), normalized to ACTB. (H) Representative images of SA-β-gal staining; blue-green staining identifies SA-β-gal-positive cells. (I) Percentage of SA-β-gal-positive cells relative to the total number of cells counted. Box-and-whisker plots show the median and interquartile range, with whiskers extending from the 5th to the 95th percentile. *P < 0.05, **P < 0.01, ***P < 0.001, and ****P < 0.0001.

Collectively, these findings suggest that impaired ClpXP-dependent proteolysis is not merely a feature of replicative senescence but may actively contribute to the development of a senescence-associated phenotype in HASMCs.

### 3.2. Enhancement of ClpXP function protects against AngII-induced premature senescence

Having established that depletion of ClpXP components promotes a senescence-associated phenotype in HASMCs, we next investigated whether enhancing ClpXP function protects against agonist-induced premature senescence. Angiotensin II (AngII), a well-established proatherogenic stimulus, induces premature senescence in VSMCs through activation of the p53/p21 pathway, thereby contributing to vascular inflammation and atherosclerosis (34).

Based on previous evidence that overexpression of the ATP-dependent unfoldase CLPX enhances ClpP-mediated proteolysis in both prokaryotic and eukaryotic systems (31, 35, 36), we used adenovirus-mediated overexpression of CLPX as a gain-of-function approach. As shown in the representative immunoblots, CLPX overexpression markedly reduced the protein abundance of the ClpXP substrate UQCRC2 under both basal and AngII-stimulated conditions, consistent with enhanced ClpXP-dependent proteolysis (Figure 3A).

**Figure 3.**
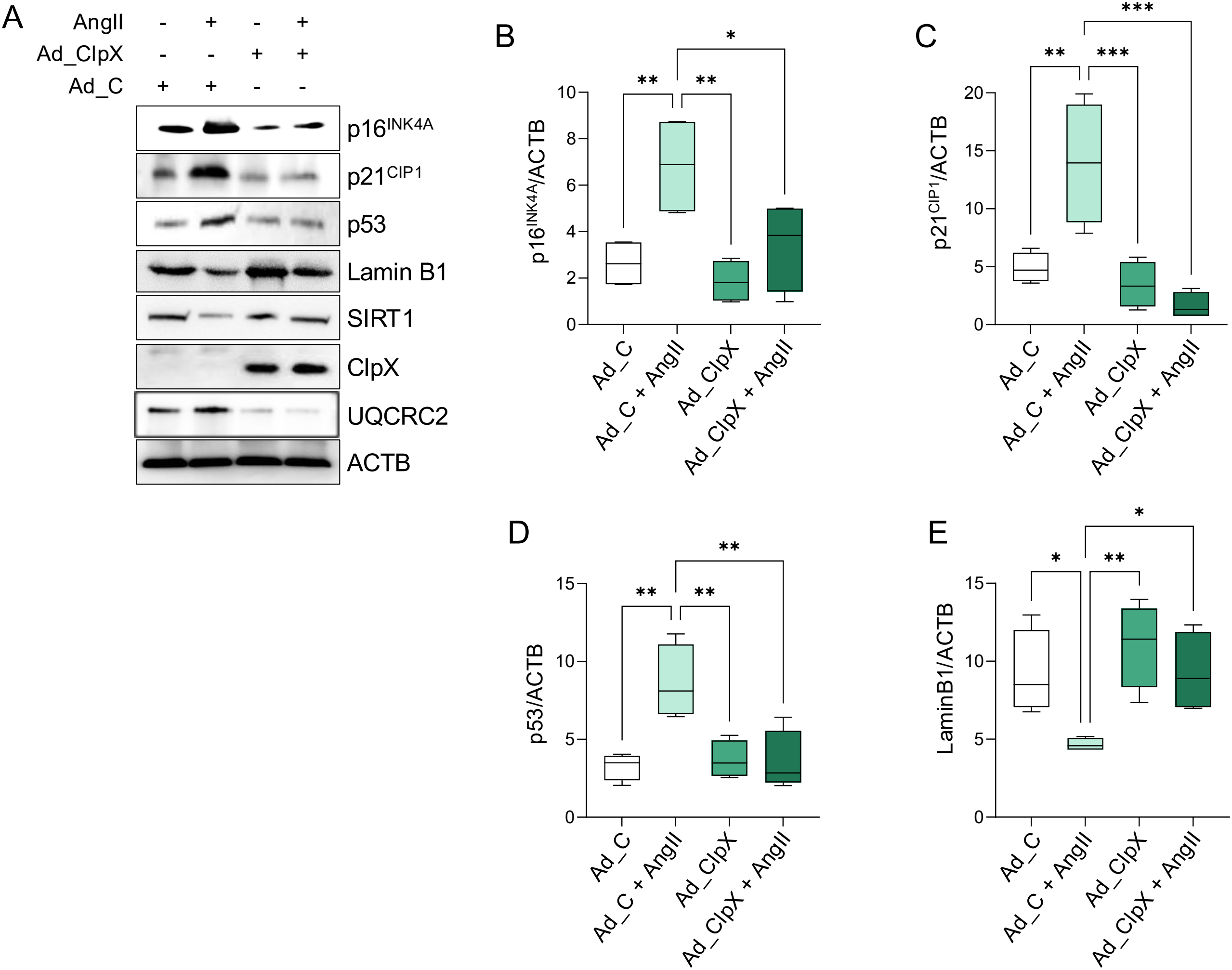
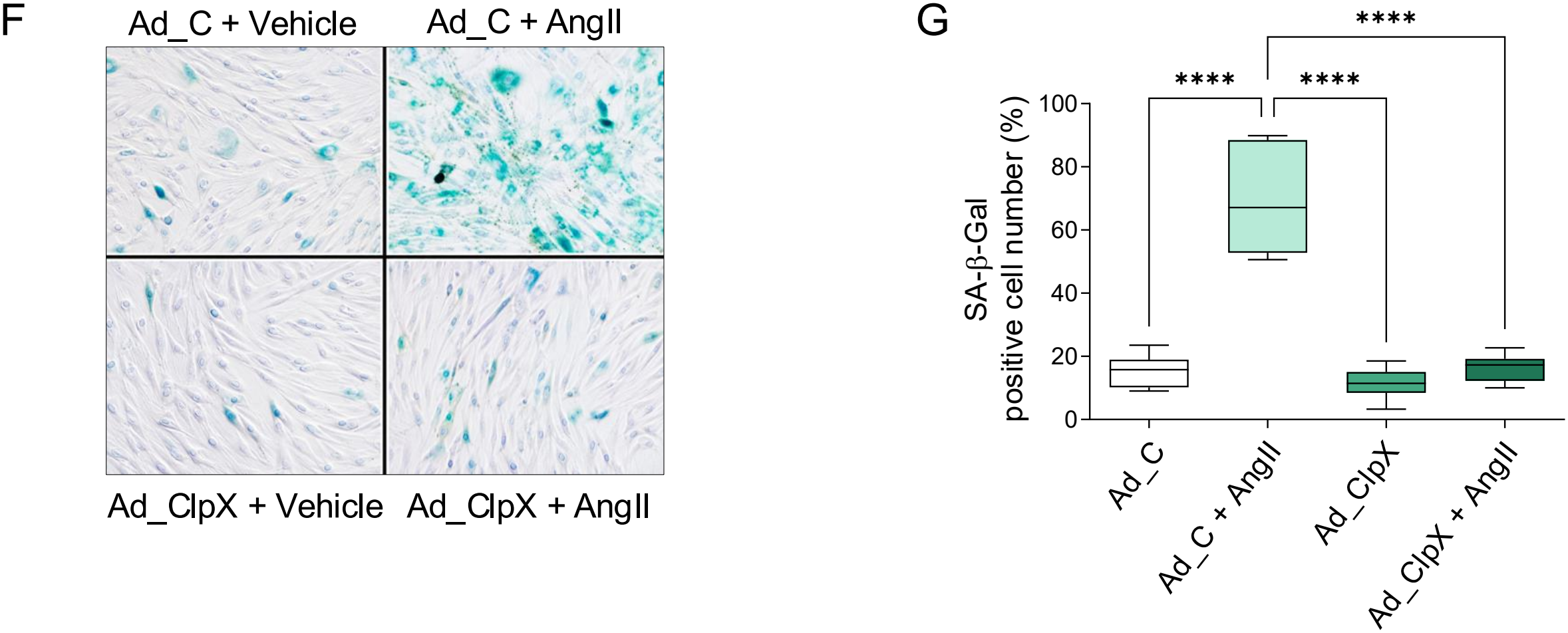
CLPX overexpression attenuates AngII-induced senescence-associated changes in HASMCs. Cells were transduced with an adenoviral vector encoding CLPX (Ad_ClpX) or control adenovirus (Ad_C) and exposed to angiotensin II (AngII; 100 nM) or vehicle. (A) Representative immunoblots of p16^INK4A^, p21^CIP1^, p53, Lamin B1, SIRT1, CLPX, UQCRC2, and ACTB. (B–E) Densitometric quantification of p16^INK4A^ (B), p21^CIP1^ (C), p53 (D), and Lamin B1 (E), normalized to ACTB. (F) Representative images of SA-β-gal staining. (G) Percentage of SA-β-gal-positive cells relative to the total number of cells counted. Box-and-whisker plots show the median and interquartile range, with whiskers extending from the 5th to the 95th percentile. *P < 0.05, **P < 0.01, ***P < 0.001, and ****P < 0.0001.

In HASMCs transduced with the control adenovirus, AngII significantly increased the protein abundance of p16^INK4A^, p21^CIP1^ and p53, while decreasing Lamin B1 abundance (Figure 3A–E). Notably, CLPX overexpression significantly attenuated all these changes (Figure 3A,B–E). Representative immunoblots also suggested that CLPX overexpression counteracted the AngII-induced decrease in SIRT1 protein abundance (Figure 3A). In agreement with these molecular findings, CLPX overexpression significantly attenuated the AngII-induced increase in the percentage of SA-β-gal-positive cells (Figure 3F,G), maintaining values close to those observed under basal conditions.

Together with our loss-of-function experiments, these findings support a protective role for ClpXP-dependent mitochondrial proteolysis against VSMC senescence and identify enhancement of ClpXP function as a potential strategy to counteract stress-induced premature senescence.

### 3.3. Pharmacological activation of ClpP protects against VSMC senescence independently of CLPX

We next sought to determine whether pharmacological activation of ClpP reproduces the protective effect of CLPX overexpression against VSMC senescence. TIC10 directly binds to ClpP and promotes the opening of the axial entrance pore of its proteolytic chamber, enabling substrate degradation independently of the ATP-dependent unfoldase CLPX (Ishizawa et al., 2019).

Based on this mechanism of action, we hypothesized that TIC10 would counteract the senescence-associated phenotype induced by ClpXP loss-of-function (Figure 2) only when is achive by CLPX depletion, but not that induced by ClpP depletion. Consistent with this hypothesis, TIC10 significantly reduced the percentage of SA-β-gal-positive cells in CLPX-depleted HASMCs, restoring values to those observed in control cells (Figure 4 A,B). In contrast, TIC10 failed to attenuate the increase in SA-β-gal-positive cells induced by ClpP depletion (Figure 4A,B). These findings are consistent with the previously described mechanism of action of TIC10 and support the requirement for ClpP, but not CLPX, for its protective effect against VSMC senescence.

**Figure 4.**
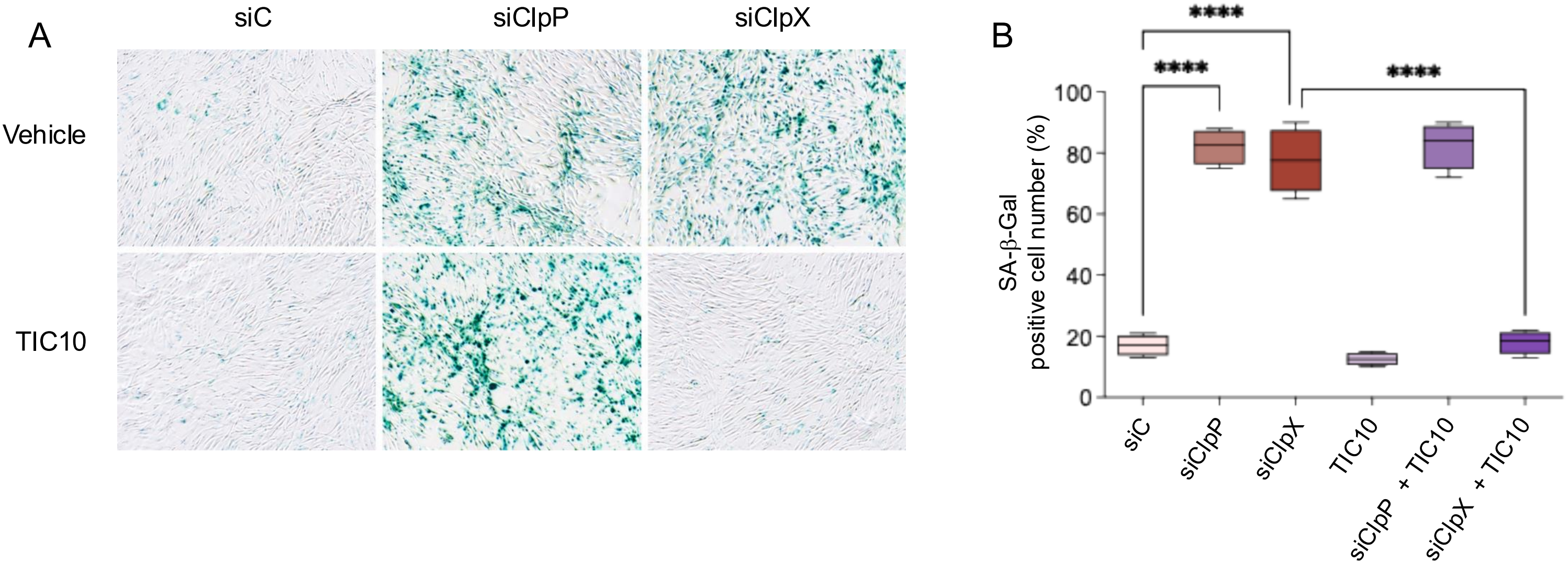
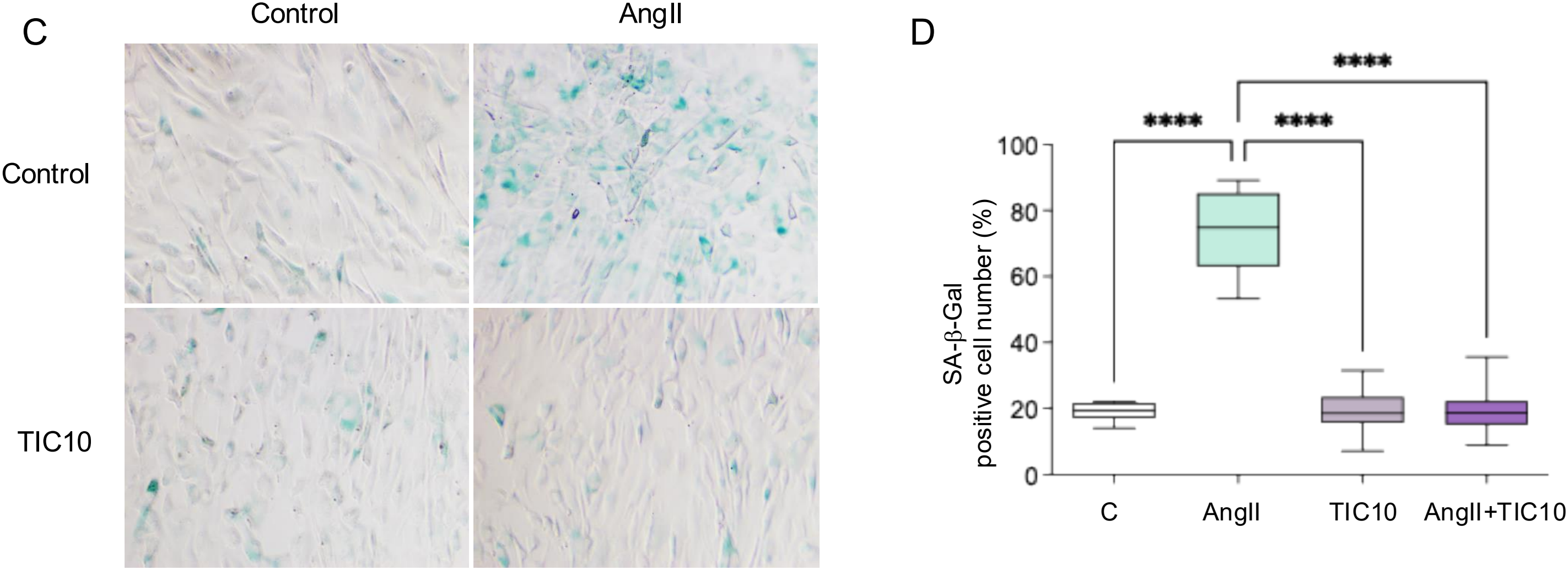
TIC10 attenuates SA-β-gal positivity following CLPX depletion or AngII exposure. (A, B) HASMCs were transfected with non-targeting control siRNA (siC), siClpP, or siClpX and treated with vehicle or TIC10 (1 µM, 48 h). (A) Representative images of SA-β-gal staining. (B) Percentage of SA-β-gal-positive cells. (C, D) HASMCs were exposed to AngII (100 nM) or vehicle in the presence or absence of TIC10 (1 µM, 48 h). (C) Representative images of SA-β-gal staining. (D) Percentage of SA-β-gal-positive cells. Box-and-whisker plots show the median and interquartile range, with whiskers extending from the 5th to the 95th percentile. ***P < 0.001 and ****P < 0.0001.

We subsequently examined whether pharmacological activation of ClpP using TIC10 protects HASMCs against AngII-induced premature senescence. Inaccordance with the results obtained with CLPX overexpression, TIC10 significantly attenuated the AngII-induced increase in the percentage of SA-β-gal-positive cells, maintaining values close to those observed under basal conditions (Figure 4B,C).

The protection of TCI10 does not seems to be exclusive to AngIII-indyced senescen siice similar result was found when senescence was induced by cholesterol (Supplementary Figure 1).

Collectively, these findings demonstrate that pharmacological activation of ClpP recapitulates the protective effect of genetic enhancement of ClpXP function against AngII-induced senescence and can overcome the senescence-associated phenotype resulting from CLPX deficiency.

### 3.4. SIRT1 contributes to the regulation of senescence-associated markers by ClpP activation

In our previous study, we demonstrated that enhancement of ClpXP activity increases the cellular NAD⁺/NADH ratio and SIRT1 activity, promoting a differentiated and anti-inflammatory VSMC phenotype (31). Given the established role of SIRT1 in cellular senescence, we sought to determine whether this signaling mechanism also mediates the protective effects of ClpP activation against VSMC senescence. To address this question, we examined the effects of TIC10 on senescence-associated markers in SIRT1 deficient HASMCs.

In cells transfected with control siRNA, TIC10 significantly decreased the protein abundance of p16^INK4A^, p21^CIP1^ and p53, while increasing Lamin B1 abundance (Figure 5A-E). Importantly, these effects were attenuated in SIRT1-depleted HASMCs, supporting the involvement of SIRT1 in the regulation of senescence-associated markers by ClpP. Notably, representative immunoblots showed that TIC10 reduced the abundance of the ClpXP substrate UQCRC2 even in SIRT1-depleted cells (Figure 5A), suggesting that the enhancement of ClpP-mediated proteolysis occurs independently of SIRT1.Collectively, these findings support a role for SIRT1 as a downstream effector of ClpP-dependent mitochondrial proteolysis in the regulation of VSMC senescence. Together with our previous findings, these observations suggest that the ClpP–NAD⁺/NADH–SIRT1 axis may represent a common mechanism through which mitochondrial proteostasis regulates both VSMC differentiation (31) and cellular senescence.

**Figure 5.**
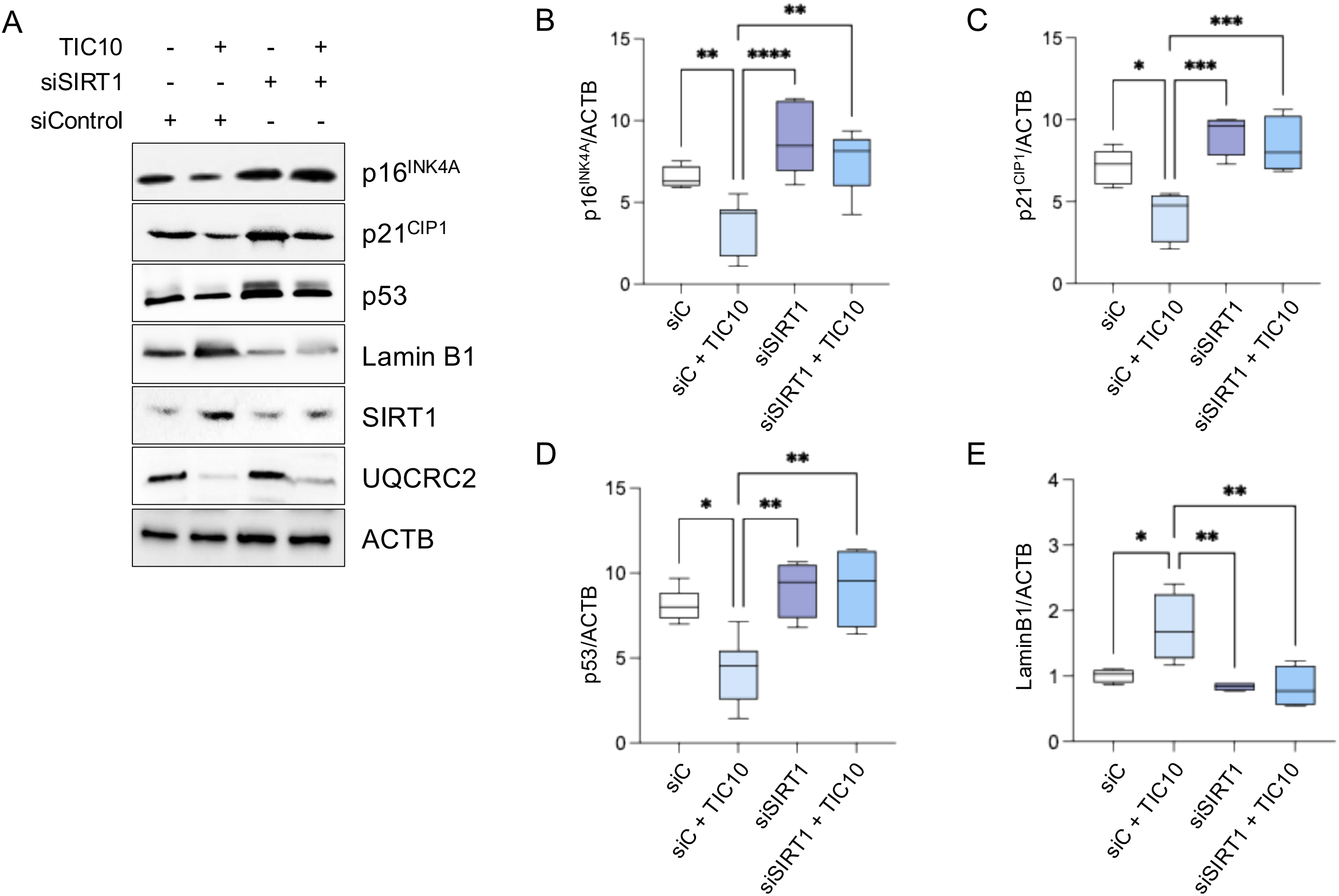
SIRT1 contributes to the regulation of senescence-associated protein abundance by TIC10 in HASMCs. HASMCs were transfected with a non-targeting control siRNA (siC) or SIRT1-targeting siRNA (siSIRT1) and treated with vehicle or TIC10 (1 µM, 48 h). (A) Representative immunoblots of p16^INK4A^, p21^CIP1^, p53, Lamin B1, SIRT1, UQCRC2, and ACTB. (B–E) Densitometric quantification of p16^INK4A^ (B), p21^CIP1^ (C), p53 (D), and Lamin B1 (E), normalized to ACTB. Box-and-whisker plots show the median and interquartile range, with whiskers extending from the 5th to the 95th percentile.*P < 0.05, **P < 0.01, ***P < 0.001, and ****P < 0.0001.

### 3.5. Pharmacological activation of ClpP attenuates vascular senescence and atherosclerosis in ApoE-deficient mice

Given the protective effects of ClpP activation against VSMC senescence in vitro, we next investigated whether pharmacological activation of ClpP attenuates vascular senescence and atherosclerosis in vivo. To this end, apolipoprotein E-deficient (ApoE−/−) mice were fed a high-fat diet for five weeks and received either TIC10 (25 mg/kg) or vehicle by oral gavage twice weekly (Figure 6A).

**Figure 6.**
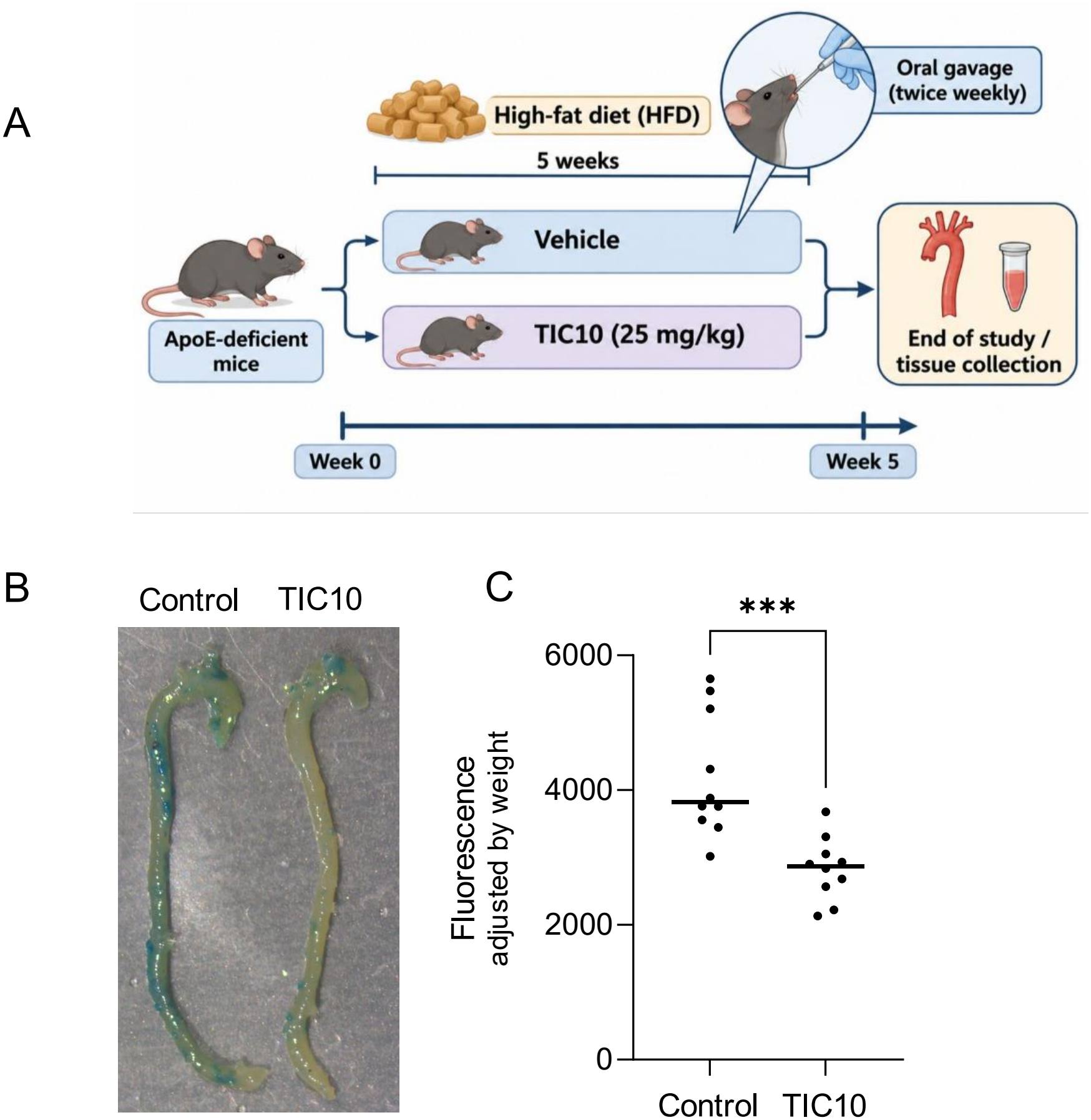
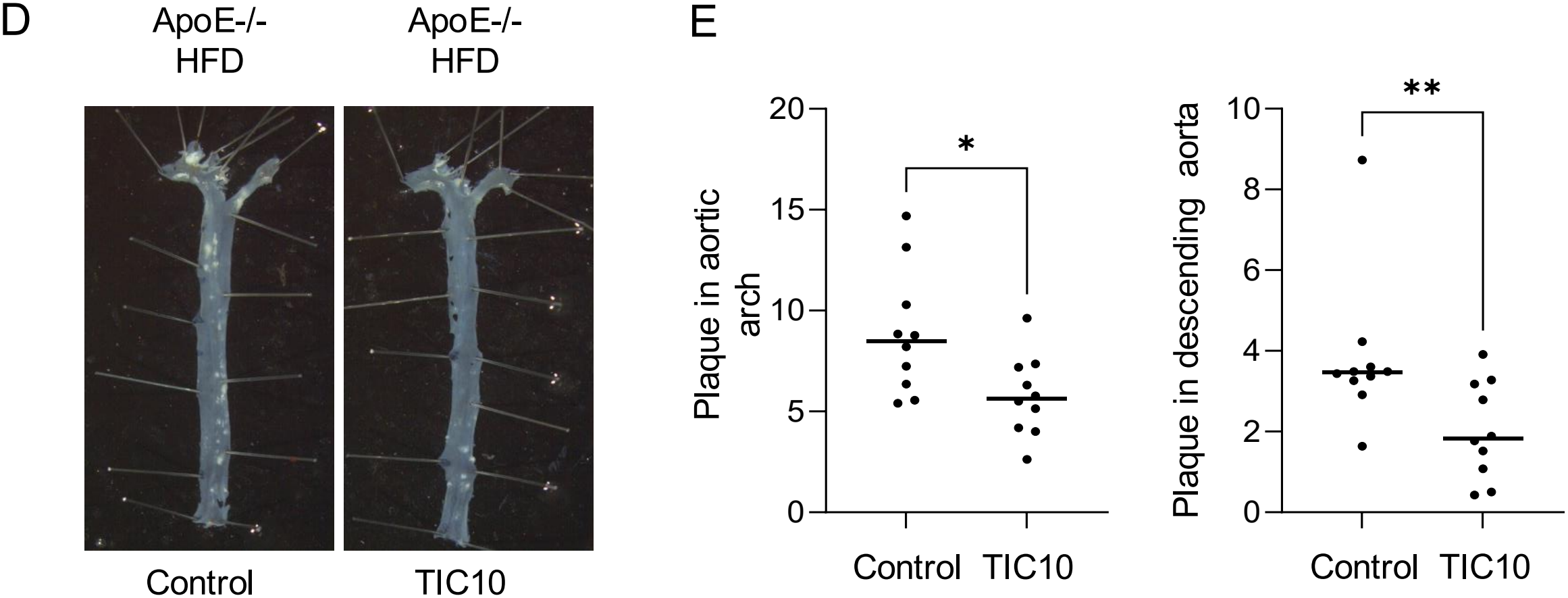
Pharmacological ClpP activation attenuates aortic senescence-associated β-galactosidase activity and atherosclerosis in ApoE-deficient mice. (A) Experimental protocol. Ten-week-old male ApoE-deficient mice were fed a high-fat diet for five weeks and received vehicle or TIC10 (25 mg/kg) by oral gavage twice weekly. (B) Representative images of whole aortas stained for SA-β-gal. (C) Quantification of aortic SA-β-gal activity using the fluorogenic substrate fluorescein di-β-D-galactopyranoside (FDG), normalized to tissue weight (relative fluorescence units per mg of tissue. (D) Representative *en face* images of longitudinally opened aortas from vehicle- and TIC10-treated mice. (E) Atherosclerotic lesion area in the aortic arch (left) and descending aorta (right), expressed as a percentage of the respective aortic surface area. Each dot represents an individual mouse; horizontal lines indicate median. *P < 0.05, **P < 0.01, and ***P < 0.001.

At the end of the treatment period, whole-aorta staining for SA-β-gal revealed a marked reduction in senescence-associated staining in TIC10-treated mice compared with vehicle-treated controls (Figure 6B). Consistent with these observations, quantitative assessment of aortic SA-β-gal activity using the fluorogenic substrate fluorescein di-β-D-galactopyranoside (FDG) revealed a significant reduction in enzymatic activity in response to TIC10 treatment (Figure 6C).

To determine whether the reduction in vascular senescence was accompanied by attenuation of atherosclerosis, we assessed atherosclerotic lesion burden by en face analysis of the aorta. Representative images showed a reduction in atherosclerotic lesions in TIC10-treated mice (Figure 6D). Quantification of lesion area revealed that TIC10 treatment significantly reduced atherosclerotic plaque burden in both the aortic arch and the descending aorta (Figure 7E).

Collectively, these findings extend our in vitro observations to an experimental model of atherosclerosis and identify pharmacological activation of mitochondrial ClpP as a potential strategy to attenuate vascular senescence and atherosclerotic lesion development.

To examine whether the molecular responses to pharmacological ClpP activation observed in HASMCs could be reproduced in other tissues in vivo, we evaluated the effects of short-term TIC10 administration on the abundance of senescence-associated proteins in cardiac tissue. Following a seven-day treatment regimen consisting of two doses of TIC10 (50 mg/kg) administered three days apart, representative immunoblots showed reduced protein abundance of p16^INK4A^, p21^CIP1^ and p53, together with increased Lamin B1 and SIRT1 abundance. Notably, these changes were accompanied by a marked reduction in the abundance of the ClpXP substrate UQCRC2, consistent with enhanced ClpP-mediated proteolysis in vivo (Supplementary Figure 2).

## 4. Discussion

The present study identifies mitochondrial ClpXP-dependent proteolysis as a potential determinant of VSMC senescence. Three complementary observations support this conclusion: replicative senescence was associated with reduced CLPX abundance and accumulation of a ClpXP substrate; depletion of either ClpP or CLPX induced multiple senescence-associated changes; and genetic or pharmacological enhancement of proteolytic function attenuated these changes. The differential response to TIC10 following ClpP or CLPX depletion provides pharmacological evidence that ClpP contributes to this protective effect. Finally, TIC10 reduced both aortic SA-β-gal activity and atherosclerotic lesion burden in ApoE-deficient mice, extending the relevance of the cell culture findings to a model of vascular disease.

An important observation is the dissociation between ClpP abundance and apparent proteolytic function during replicative senescence. Despite an increase in ClpP, P11 cells displayed reduced CLPX and increased UQCRC2 abundance. A similar pattern was observed following CLPX depletion. This is consistent with the organization of the ClpXP complex, in which CLPX mediates substrate recognition and translocation into the ClpP chamber (23). Consequently, ClpP expression alone may be a poor indicator of ClpXP function. Because UQCRC2 abundance is influenced by synthesis, degradation and mitochondrial content, direct substrate turnover measurements and normalization to mitochondrial mass will be important to establish the extent of altered proteolytic activity.

The changes in ClpXP composition observed here may represent a mitochondrial component of the broader decline in proteostasis associated with cellular senescence (22). Increased ClpP abundance could reflect a compensatory response that is insufficient to restore proteolytic function when CLPX is limiting. Whether CLPX loss is an initiating event or a consequence of senescence remains unresolved. Determining the transcriptional and post-translational mechanisms controlling CLPX abundance during replicative and stress-induced senescence may clarify this relationship.

The differential response of ClpP- and CLPX-depleted cells to TIC10 is consistent with direct pharmacological activation of ClpP independently of the unfoldase (27). This distinction is important because pharmacologically activated ClpP need not retain the substrate selectivity of physiological ClpXP. Our findings support a requirement for ClpP in the TIC10 response but do not establish that every downstream effect is exclusively mediated by ClpP. TIC10 was originally characterized as an inducer of TRAIL signaling (26), and additional targets or downstream pathways may contribute to its effects. Genetic activation through CLPX overexpression provides complementary evidence that the physiological complex itself participates in the regulation of senescence-associated responses.

Our findings extend the mechanistic framework established in our previous study, in which we demonstrated that pharmacological activation of ClpP with TIC10 increases the cellular NAD⁺/NADH ratio and SIRT1 activity in HASMCs under the same treatment conditions used here (1 µM TIC10 for 48 h) (31). While our previous work identified the ClpP–NAD⁺/NADH– SIRT1 axis as a regulator of VSMC differentiation and inflammatory phenotype, the present findings implicate this pathway in the regulation of VSMC senescence. The decreased protein abundance of SIRT1 following ClpP or CLPX silencing, together with the attenuation of the effects of TIC10 on senescence-associated markers upon SIRT1 depletion or inhibition, supports the concept that SIRT1 functions as a downstream effector of mitochondrial proteolysis. The apparent reduction in UQCRC2 abundance in response to TIC10 despite SIRT1 silencing or inhibition is consistent with this interpretation. Collectively, these findings suggest that ClpP-dependent regulation of NAD⁺ metabolism and SIRT1 activity may constitute a common mechanism linking mitochondrial proteostasis to the maintenance of VSMC differentiation and the suppression of cellular senescence.

Although the effects of TIC10 on the cellular NAD⁺/NADH ratio and SIRT1 catalytic activity have been established under equivalent treatment conditions in our previous study, whether replicative senescence or pathological stimuli modify these metabolic responses remains to be determined. Furthermore, the present data do not establish SIRT1 dependence for every individual senescence-associated marker.

A plausible link between mitochondrial proteolysis and SIRT1 is the regulation of NAD+ metabolism.

Complex I oxidizes NADH, and ClpXP participates in the turnover of subunits of its NADH-oxidizing N module (37, 38). Selective remodeling of respiratory complexes could therefore alter NADH oxidation or the balance of NAD+-dependent metabolic reactions. However, neither the direction of these fluxes nor the subcellular NAD+ pools can be inferred from steady-state protein abundance or the NAD+/NADH ratio alone. Establishing whether ClpP activation preserves nuclear or cytosolic NAD+ availability and promotes SIRT1 activity during senescence will require direct metabolic and enzymatic measurements.

The direction of the effect of ClpP modulation is not universal. Loss of ClpP alleviates a mitochondrial cardiomyopathy (39), whereas in VSMCs we find that loss of ClpP or CLPX induces senescence. The balance probably depends on the cell type, on which substrates accumulate and on the timing of the intervention (28).

The relationship between VSMC differentiation and senescence is particularly relevant to our findings. Kaistha et al. (13) showed that replicative and DNA damage-induced senescence are accompanied by the induction of genes associated with a fibromyocyte-like phenotype, despite marked suppression of cell proliferation. In a model of telomere damage, VSMCs exhibited an impaired capacity to re-express contractile markers in response to TGF-β, in part through activation of the STING–TBK1–IRF3 pathway. These observations suggest that senescence can contribute to the persistence of phenotypically modulated VSMCs rather than merely restricting their proliferation. Given our previous demonstration that ClpXP activation promotes VSMC differentiation through a SIRT1-dependent mechanism (31), the present findings raise the possibility that mitochondrial proteostasis coordinates VSMC differentiation and senescence. Whether ClpP activation preserves the capacity of VSMCs to undergo re-differentiation, or modulates the DNA-sensing pathway remains to be determined.

The reduction in atherosclerotic burden following TIC10 treatment is consistent with the possibility that mitochondrial proteostasis influences vascular disease. However, reduced aortic SA-β-gal activity and plaque area are concurrent outcomes; these data do not establish that the reduction in plaque burden is mediated by VSMC senescence. Systemic effects on other vascular or immune cell populations, lipid metabolism and lesion composition remain possible. TIC10 (dordaviprone) has been approved for a glioma indication and carries safety warnings (40, 41). Translation to chronic vascular disease would require dedicated evaluation of target selectivity, dosing, tolerability and cardiovascular safety.

Finally, although whole-aorta SA-β-gal activity does not allow us to determine the relative contribution of VSMCs and other vascular cell populations to hypercholesterolemia-associated senescence or their respective responses to TIC10, cellular senescence across multiple cell types is known to contribute to the development and progression of atherosclerosis (6, 10). Thus, regardless of the cellular origin of the senescence-associated signal, the reduction in overall aortic SA-β-gal activity, together with the decreased atherosclerotic burden, highlights the potential vascular benefit of pharmacological ClpP activation. Whether this protective effect involves multiple vascular cell populations remains an important question for future studies.

In conclusion, these findings support a previously unrecognized role for mitochondrial ClpXP in restraining VSMC senescence-associated changes and identify pharmacological ClpP activation as a potential approach to attenuate vascular senescence and atherosclerosis.

## Figure legends

**Supplementary Figure 1. TIC10 attenuates cholesterol-induced accumulation of p16^INK4A^ in HASMCs.** Cells were exposed to cholesterol complexed with methyl-β-cyclodextrin (CHO; 10 µg/mL, 72 h) or vehicle in the presence or absence of TIC10 (1 µM, 48 h). Representative immunoblots show p16^INK4A^ and UQCRC2 protein abundance, with β-tubulin (TUBB) shown as a loading control. Densitometric quantification of p16^INK4A^ is shown in the lower panel. Bars and error bars represent mean SEM. *P < 0.05, **P < 0.01, ***P < 0.001 and ****P < 0.0001.

**Supplementary Figure 2. Short-term TIC10 administration alters the abundance of senescence-associated proteins in murine cardiac tissue.** Mice received intraperitoneal injections of TIC10 (50 mg/kg per injection) on days 1 and 4, and hearts were collected on day 7. The upper panel depicts the experimental protocol; the lower panel shows representative immunoblots of p16^INK4A^, p21^CIP1^, p53, Lamin B1, SIRT1, UQCRC2, and ACTB in cardiac lysates from vehicle- and TIC10-treated mice. Each lane corresponds to an individual mouse.

## Ethical standards

Animal procedures were approved by the Institutional Animal Care and Use Committee under protocol PROTO201800048 (Emory University) and PROTO201900033 (Florida State University) and conducted in accordance with the NIH Guide for the Care and Use of Laboratory Animals.

This manuscript does not contain clinical studies or patient data.

## Declarations

## CRediT authorship contribution statement

Felipe Paredes: Writing – review & editing, Data curation, Conceptualization. Katherine Bazan-Llabres: Data curation. Francisca Munoz: Data curation, Writing – review & editing. Gloria Salazar: Data curation, Resources, Methodology, Funding acquisition, Conceptualization. Alejandra San Martin: Writing – review & editing, Writing – original draft, Resources, Project administration, Investigation, Funding acquisition, Data curation, Conceptualization.

