## Supplementary figures and images for "Mitochondrial ClpXP restrains vascular smooth muscle cell senescence and pharmacological ClpP activation attenuates aortic senescence and atherosclerosis"

### Supplementary Figures

#### Supplementary Figure 1

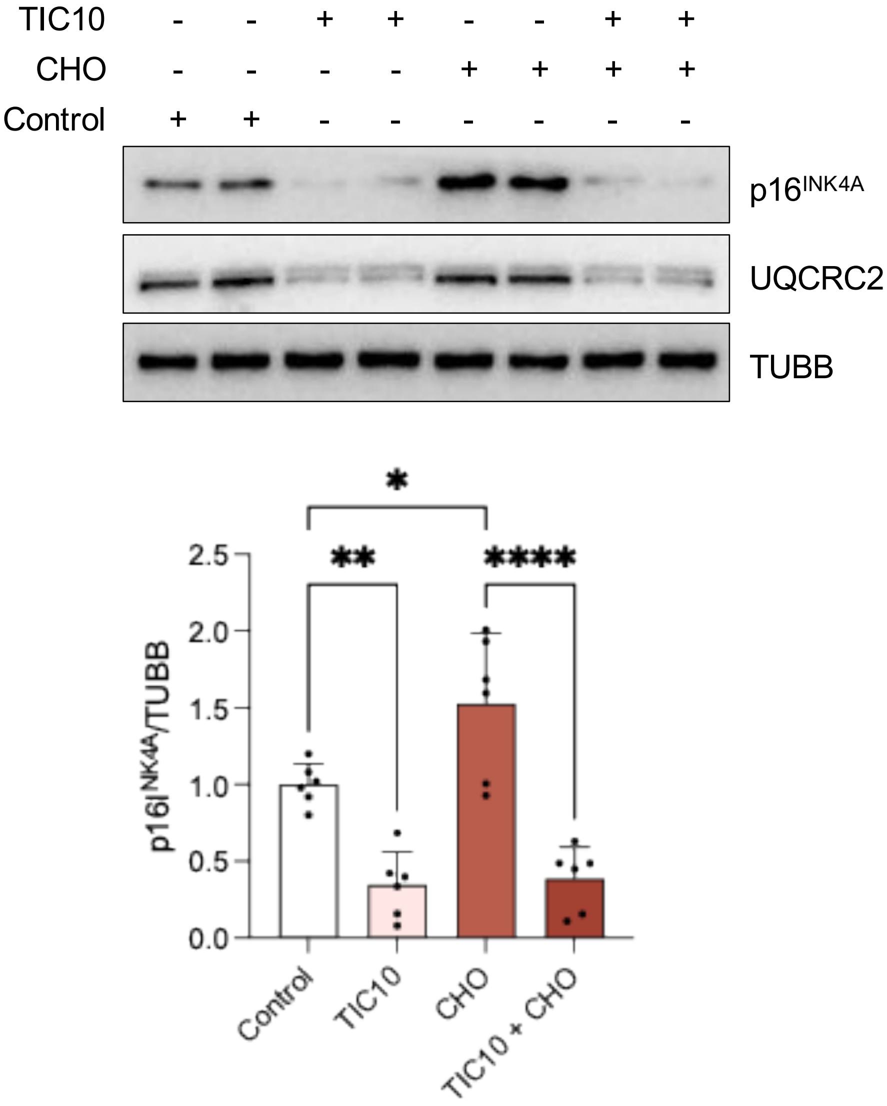

#### Supplementary Figure 2

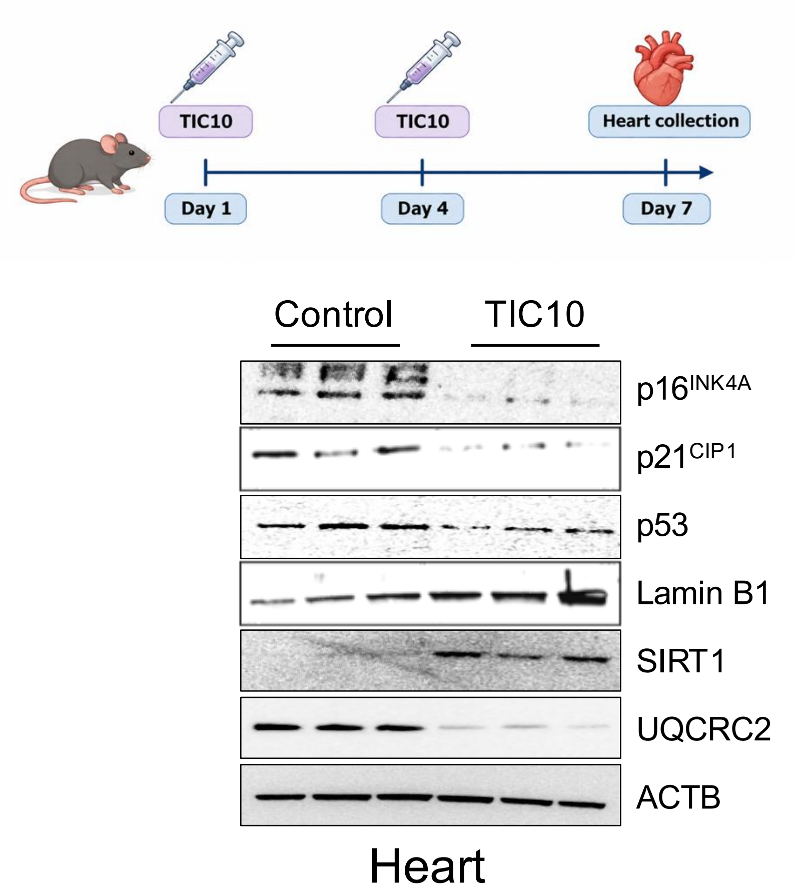
